# Changes in transcription factor binding cannot explain the high context-specificity of regulated targets

**DOI:** 10.64898/2026.12.15.774289

**Authors:** Alena L. Bishop, Elçin Ünal, Gloria A. Brar

## Abstract

Stress-response transcription factors (TFs) activate gene expression in response to environmental insults, yet many also function during development without external stress. It has remained unclear whether distinct transcriptional responses are deployed in these distinct contexts, and whether any such differential regulation would result from differential TF binding. Here, we compare exogenous (stress) and endogenous (gametogenesis) activation of four budding yeast TFs: Hsf1, Skn7, Msn2, and Msn4. Combining acute TF depletion, genome-wide transcriptional profiling, and TF binding maps, we defined their regulatory and binding landscapes across basal, stress, and gametogenesis conditions. Each TF regulated largely distinct gene sets during stress and gametogenesis. Consistent with recent findings, binding poorly predicted TF-dependent expression across all conditions, and critically, changes in binding rarely predicted changes in regulation. Together, our findings reveal remarkably high context-specificity to both the promoter binding patterns and the transcriptional programs driven by stress-response TFs, with surprisingly little relationship between the two. These results point to additional layers of control beyond the classical model of promoter binding directly influencing gene regulation, even for well-characterized stress regulators. These findings have broad implications for interpreting TF binding data and for understanding how conserved regulators are deployed to drive diverse changes across cellular states.

## Introduction

Transcription factor (TF)-mediated gene expression determines how a cell responds to both intrinsic and extrinsic cues^1–4^. Stress-response TFs have traditionally been studied in the context of harsh environmental insults, but many are also activated endogenously during development^5–10^. One such context is gametogenesis, a conserved process consisting of meiosis coupled to gamete construction. We recently showed that loss of several stress-response TFs (Hsf1, Skn7, Msn2, Msn4) during meiosis compromises gamete fitness^11^. Classically, Hsf1 regulates proteostasis and heat shock genes, Skn7 the oxidative stress response, and the paralogs Msn2 and Msn4 a broad range of environmental stressors^12–14^. However, these TFs also regulate distinct transcriptional programs during gametogenesis^11^. Whether these meiotic targets resemble the stress-induced targets, and whether they are directly regulated by TF binding, is unknown. More broadly, the degree of context-specificity of stress-response TF-driven programs has been an open question. Potential models include that similar targets are activated by multiple endogenous and exogenous cues, that a subset of targets are activated in endogenous activation conditions compared to saturated exogenous stressors, or that distinct triggers activate distinct targets through the same TF. Here, we sought to distinguish between these possibilities.

The prevailing model of TF function in yeast is that DNA sequence-specific TFs bind upstream of their targets and directly influence transcription via interactions with cofactors and transcription machinery^4^. While this model is supported by many individual examples, more recent genome-wide studies have found that TF binding and TF-dependent regulation overlap far less than the model predicts, suggesting more complex regulatory mechanisms exist in the vast majority of cases^15–17^. In particular, under basal conditions, binding of most TFs is not predictive of expression supported by that TF, and most TF-supported expression is not associated with TF binding as detected by standard methods, including chromatin immunoprecipitation (ChIP)^15^. Important questions following this study include whether the magnitude of TF binding signal predicts the magnitude of regulation, and whether changes in detectable TF binding drive changes in TF-driven expression across different cellular states. Stress-response TFs offer a useful test case because they can be activated in distinct ways: exogenously, by applied environmental stress, and endogenously, during developmental programs. If binding reliably predicts regulation, then changes in binding between these contexts should be predictive of changes in gene expression.

Core mechanisms of transcriptional regulation are conserved across eukaryotes^4^, and budding yeast offers a highly tractable system in which to study them, allowing direct comparison of TF binding and regulation across contexts. We combined acute TF depletion and RNA-seq to identify genes regulated by Hsf1, Skn7, Msn2, and Msn4 under basal conditions, in response to heat or oxidative stress, and during gametogenesis. This platform allowed us to test the degree of context-specificity in transcriptional targets of the same TF activated in different conditions. We found that each TF regulates a largely non-overlapping transcriptional program during environmental stress, a context of exogenous activation, and gametogenesis, a context of endogenous activation. Among activation conditions measured for each TF, we observed target overlap of only 10 – 19%. Because we mapped the genome-wide binding locations of each TF in parallel to measurements of expression changes, we were able to assess whether the relationship between TF binding and regulation differs when the same TF is activated exogenously versus endogenously. Remarkably, among activation conditions tested, there was low overlap between TF binding and regulatory targets. A range of 18 – 73% of regulatory targets showed significant TF binding, and even fewer TF-bound genes exhibited significant TF-dependent expression (10 – 34%). Additionally, the magnitude of TF binding did not correlate strongly with downstream gene regulation in any condition. Binding was a poor predictor of context-specific regulation, with context-specific TF binding differences typically explaining context-specific expression differences for less than 15% of genes. These data support the growing body of work suggesting TF binding cannot be used to infer regulation and more complex mechanisms of gene regulation beyond the conventional default model must be considered.

## Results

### Acute depletion of stress-response TFs reveals disparate transcriptional programs in different contexts

To investigate the regulatory targets of Hsf1, Skn7, Msn2, and Msn4 across basal, stress, and gametogenesis conditions (Fig. 1A), we used the AID2 system^18^ to induce rapid and efficient depletion of each TF. We tagged each TF at its endogenous locus with a 3V5 epitope and IAA17 auxin-inducible degron (hereafter AID); because Msn2 and Msn4 are paralogs, we tagged both in the same strain to allow for simultaneous depletion. In the depletion strains, we additionally placed *OsTIR1^F74G^* under the control of the copper-inducible P*_CUP1_* promoter. Upon addition of CuSO_4_ and the auxin analog 5-Ph-IAA, the tagged TF was targeted for proteasomal degradation in the depletion strain, while TF protein levels remained unchanged in the control strain (Fig. 1B). To ensure the tagged TFs retained function, we compared the growth of prototrophy-matched wild type (WT), delete (*Δ*), and AID-tagged (TF-AID) control and depletion strains. In all cases, the WT and TF-AID control strains exhibited similar growth rates, indicating the AID tags themselves did not impair TF function (Fig. 1C). Skn7-AID depletion during oxidative stress and Msn2/Msn4-AID depletion during heat or oxidative stress led to impaired growth resembling the corresponding *TFΔ* strain, indicating the TFs were sufficiently depleted to have a functional consequence. Because *HSF1* is essential, growth was assessed under basal conditions, where a severe growth defect confirmed effective Hsf1 depletion.

**Fig. 1.**
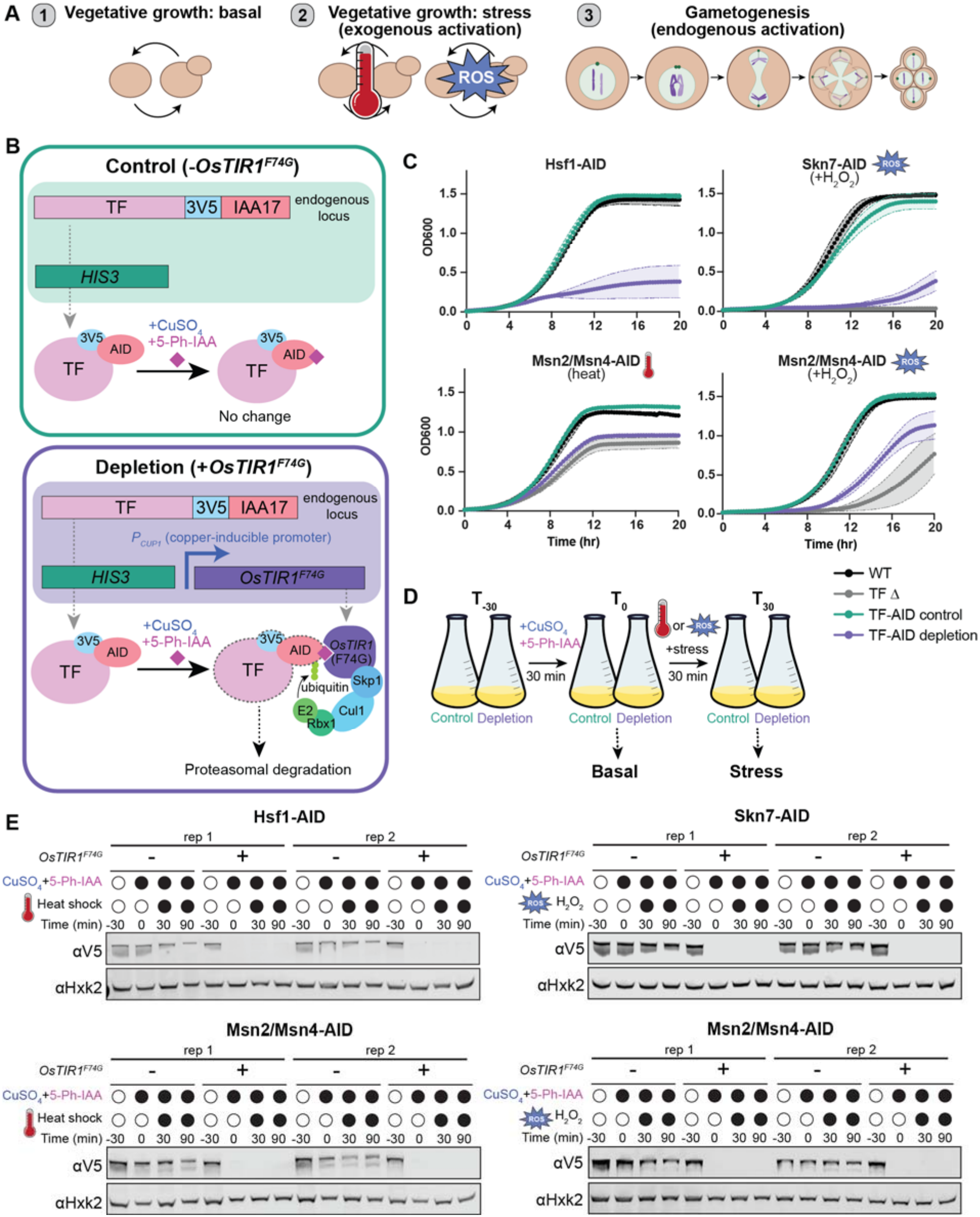
Stress-response TFs are acutely depleted using AID2 system. **A** Schematic showing three conditions (basal, stress, gametogenesis) under which TF targets were investigated in this study. Thermometer indicates heat stress, and “ROS” indicates oxidative stress. **B** Schematics of control (top) and depletion (bottom) conditions using AID2 system. Genotypes are shown in shaded regions. In both strains, the TF is tagged at the endogenous locus with a 3V5 epitope for immunoblotting and immunoprecipitations and an IAA17 degron for depletion (hereafter AID). Control and depletion strains are prototrophy matched. Only the depletion strains contain *OsTIR1^F74G^* under the copper-inducible *P_CUP1_* promoter at the *HIS3* locus. Upon addition of CuSO_4_ and the auxin analog 5-Ph-IAA, *OsTIR1^F74G^* is expressed and the tagged protein is ubiquitinated, targeting it for proteasomal degradation. **C** Growth curves comparing WT, TFΔ (*skn7*Δ or *msn2*Δ *msn4*Δ), TF-AID control (−*OsTIR1^F74G^*) and TF-AID depletion (+*OsTIR1^F74G^*) strains grown in YPD with 50 µM CuSO_4_ and 100 µM 5-Ph-IAA. Heat stress (37 °C) or oxidative stress (2 mM H_2_O_2_) was applied where indicated. Strains were all prototrophy matched. **D** Schematic of RNA-seq experiment to identify basal and stress-induced TF regulatory targets; see methods for details. **E** Western blots showing Hsf1-AID (top left), Skn7-AID (bottom left), and Msn2/Msn4-AID (right) protein levels in control (−*OsTIR1^F74G^*) and depletion (+*OsTIR1^F74G^*) conditions throughout experiment described in D. Heat or oxidative stress applied where indicated. Msn4-AID is the faint, slightly smaller band below the brighter Msn2-AID band.

To identify the transcriptional targets of each TF, we compared the transcriptomes of control and depletion strains, based on duplicate RNA-seq data collected during basal and stress conditions (Fig. 1D). For Hsf1, we induced heat stress by shifting cultures to 39 °C; for Skn7 we induced oxidative stress by adding 2 mM H_2_O_2_; and because Msn2 and Msn4 respond to diverse stressors, we separately applied both heat and oxidative stress. Following addition of CuSO_4_ and 5-Ph-IAA during these experiments, all four TFs were depleted to nearly undetectable levels within 30 minutes after depletion, when we collected samples for analysis (Fig. 1E).

We recently also conducted RNA-seq on TF-AID control and depletion strains during gametogenesis, a context where these stress TFs are endogenously activated in the absence of external stress^11^. We next set out to compare TF-dependent genes during gametogenesis to those during basal and stress conditions. RNA-seq data from all experiments were highly reproducible, with Pearson’s correlation coefficients ≥ 0.98 between replicates (Fig. S1). By comparing the genome-wide fold changes in gene expression between control and depletion strains in each condition, we found that most targets were uniquely TF-regulated in specific conditions; few were shared among conditions (Fig. 2A). We identified genes that were TF-dependent specifically during stress and others that were TF-dependent only during gametogenesis (Fig. 2B-D). These included genes such as *GRE3* that were Hsf1-dependent only during gametogenesis even though they were also upregulated during heat shock (Fig. 2B), and others such as *PDR15* that were Msn2/Msn4-dependent during heat and oxidative stress but not during gametogenesis even though they were still upregulated in this condition (Fig. 2D). Other genes were specifically highly expressed and TF-dependent only during one condition, such as *ALG7* during oxidative stress in the Skn7-AID experiment (Fig. 2C).

**Fig. 2.**
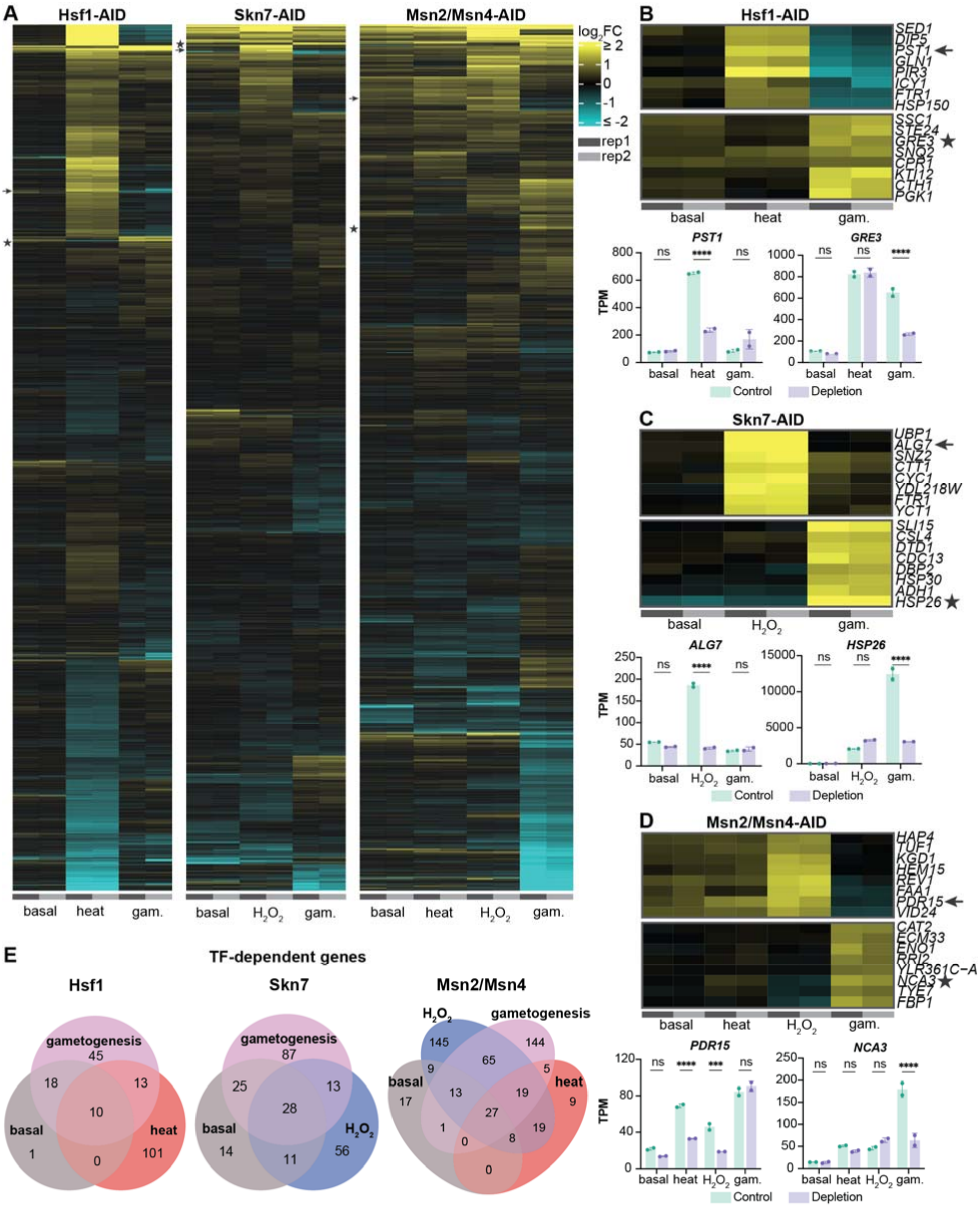
Stress-response TFs regulate genes in a context-specific manner. **A** Heatmaps showing log_2_ fold changes (control versus depletion) in transcript abundance for Hsf1-AID (left), Skn7-AID (middle), and Msn2/Msn4-AID (right) RNA-seq experiments. Columns represent individual samples and are grouped by condition (basal, stress [heat or H_2_O_2_], gametogenesis) and ordered by replicate (1, 2). For gametogenesis, one timepoint exhibiting high TF activity is shown (5 hr for Hsf1, 24 hr for Skn7, 5.5 hr for Msn2/Msn4). Rows represent genes and are hierarchically clustered using Euclidean distance and Ward’s D2 linkage. Cyan denotes lower and yellow denotes higher expression in the control relative to the corresponding depletion. Arrows and stars indicate regions shown in zoomed insets in B-D. **B-D** Zoomed insets of heatmaps in A showing example genes that are positively regulated by Hsf1 (B), Skn7 (C), or Msn2/Msn4 (D) specifically during stress (arrow) or during gametogenesis (star). TPM values from control and depletion strains for example genes during each experiment are shown below heatmap insets. Statistical significance determined by two-way ANOVA with Šídák’s multiple comparisons test (**** P_adj_ < 0.0001, *** P_adj_ < 0.0005) **E** Venn diagrams showing overlap of TF-dependent genes under different conditions. Number of genes shown in each section. TF-dependent genes are defined as those whose expression is significantly (P_adj_ ≤ 0.01) higher in control versus depletion (log_2_ fold change ≥ 0.5) See Fig. S2 and methods for details.

To comprehensively identify TF-dependent genes, we used differential expression analyses comparing transcript levels in control and depletion strains (P_adj_ ≤ 0.01, log_2_ fold change ≥ 0.5) to identify genes positively regulated by each TF under basal, stress, and gametogenesis conditions (Fig. S2). For the stress conditions, we specifically identified stress-induced TF-dependent genes by limiting the results to genes that were upregulated following stress induction in the control strain. This analysis revealed 29, 124, and 86 Hsf1-dependent genes during basal, heat, and gametogenesis conditions, respectively (Fig. S2A, Table S4). We additionally identified 78, 108, and 153 Skn7-dependent genes during basal, oxidative stress, and gametogenesis conditions, respectively (Fig. S2B, Table S5). Finally, we identified 75, 87, 305, and 274 Msn2/Msn4-dependent genes during basal, heat, oxidative stress, and gametogenesis conditions, respectively (Fig. S2C, Table S6). Comparing TF-dependent gene sets across conditions revealed that basal regulatory targets for each of the TFs tended to mostly overlap with TF-dependent genes during stress and gametogenesis (Fig. 2E). However, stress-induced and gametogenesis targets generally exhibited lower overlap with each other, and each had many unique targets (Fig. 2E). Rather than forming nested subsets, these target sets were largely condition specific. Overall, we found 12%, 19%, and 10% of targets shared among stress and gametogenesis conditions for Hsf1, Skn7, and Msn2/4, respectively. This suggests that while stress-response TFs are endogenously activated during gametogenesis, they regulate distinct transcriptional programs compared to activation during exogenous stress.

### Low overlap between TF binding and regulatory targets across multiple activation conditions

We next wanted to identify which of these TF-dependent genes were directly regulated by each TF. To address this, we conducted chromatin immunoprecipitation followed by sequencing (ChIP-seq) in duplicate for each TF under basal, stress, and gametogenesis conditions matched to those used in the RNA-seq experiments. We identified genes whose promoters contained a significant ChIP peak (q ≤ 0.05 and IP over input fold enrichment ≥ 5, Table S7-9). For conditions with substantial TF binding, replicates were highly correlated, with Pearson’s correlation coefficients ≥ 0.94 (Fig. S3). Only genes with significant ChIP peaks in both replicates were considered binding targets. Comparing these lists of TF-bound genes with the previously identified TF-dependent genes (Fig. S2) revealed low overlap between binding and regulation across TFs and conditions (Fig. 3A). This is in line with previous reports that despite the conventional model of direct regulation of gene expression by TFs, there is remarkably low overlap between TF binding and regulatory targets^15–17,19,20^. In general, there were many more bound genes than regulatory targets, with only 10 – 34% of TF-bound genes showing significant TF-dependent regulation under the activating conditions examined (stress and gametogenesis). This finding suggests widespread binding without detectable regulatory consequences, which may, in some cases, be due to redundancy with other TFs^16^. In all cases, bound promoters were significantly enriched for known TF binding motifs (Fig. S4). However, TFs generally bind only a subset of motif-containing sites^21–23^, and accordingly we saw that known motifs were also commonly found in unbound promoters, making their presence alone a poor predictor of TF binding (Fig. S4). For all TFs, a substantial fraction of regulatory targets were not bound. Under activating conditions, the portion of regulatory targets that showed significant binding ranged from 18 – 73%, suggesting that regulation of the remaining genes may reflect either binding below our threshold of detection or indirect effects of TF depletion. Our use of an acute depletion system, however, minimizes indirect effects associated with gene deletion and prolonged absence of the TF.

**Fig. 3.**
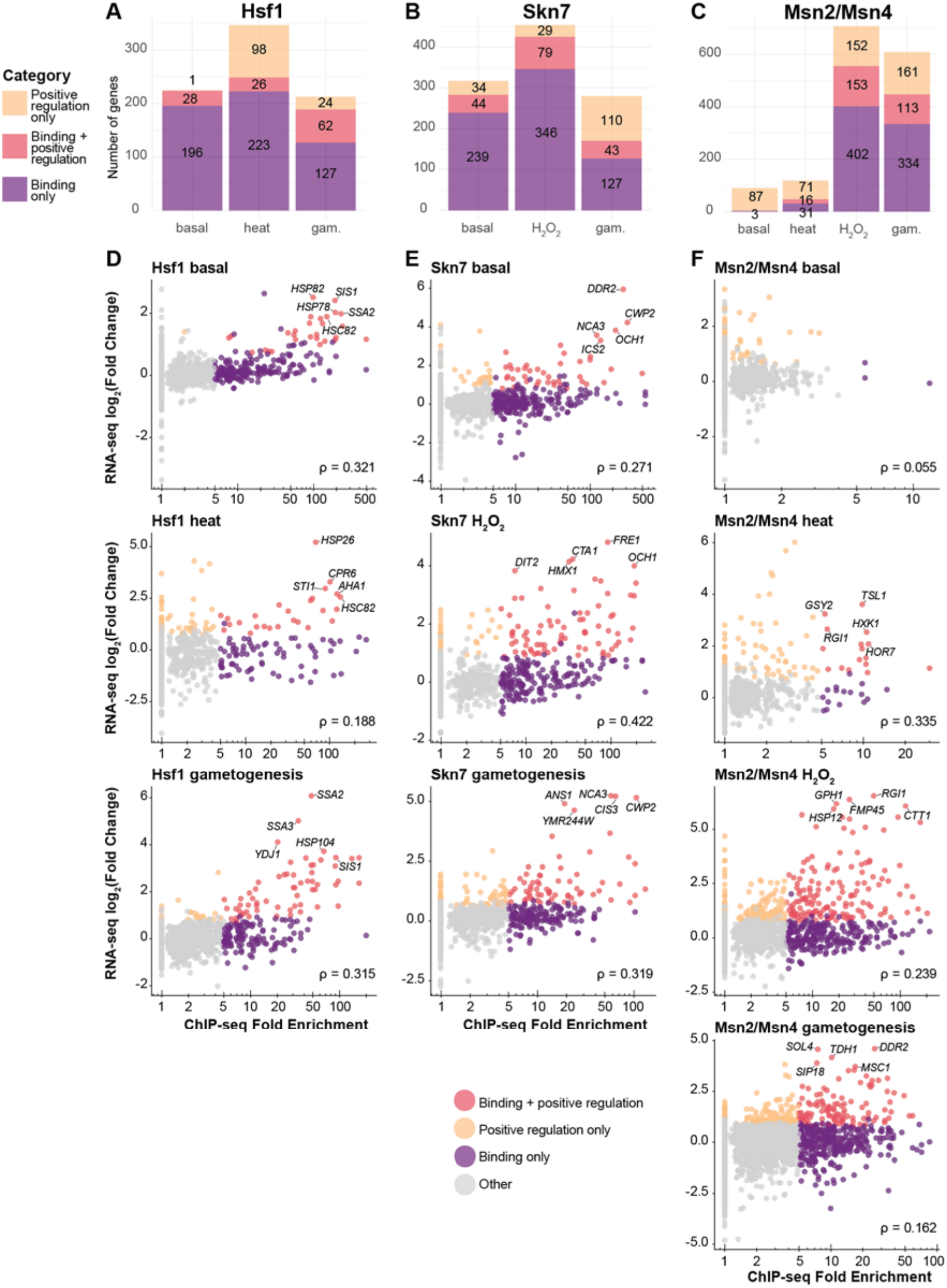
Low overlap between TF binding and regulatory targets. **A-C** Stacked bar plots showing numbers of genes that are positively regulated, bound, or both by Hsf1 (A), Skn7 (B), or Msn2/Msn4 (C) during basal, stress (heat or H_2_O_2_), and gametogenesis (gam.) conditions. Positively regulated targets are defined as genes whose expression is significantly (P_adj_ ≤ 0.01) higher (log_2_ fold change ≥ 0.5) in the control versus the corresponding depletion condition. For stress conditions, genes are limited to those that are upregulated by stress. Binding targets are defined as genes that contain a ChIP peak with fold enrichment (IP over input) ≥ 5 within their promoter (defined as 1 kb upstream of gene) in both replicates. See methods for details. **D-F** Scatter plots comparing ChIP-seq fold enrichment (x-axis, log scale) to RNA-seq log_2_ fold change (y-axis) values for Hsf1 (D), Skn7 (E), or Msn2/Msn4 (F) during basal, stress (heat or H_2_O_2_), and gametogenesis experiments. Spearman correlation values (ρ) for all genes with a peak (no FE cutoff) are shown in the bottom right of each plot. Positively regulated and bound gene categories are defined as in A-C. The ChIP fold enrichment value plotted is the minimum value from the two replicates. Genes without any ChIP peak were assigned a fold enrichment value of 1 for plotting purposes but were not included in the correlation calculation. The five bound and positively regulated genes with the largest log_2_ fold change are labeled.

The low overlap between detectable TF binding and TF-dependent regulation was unexpected, given longstanding models of TF activity, and led us to investigate whether these results were driven by cases in which the magnitude of binding or regulation was small. To test this, we compared the magnitude of regulation (RNA fold change) with the level of binding (ChIP fold enrichment) without restricting the analyses to genes whose binding and regulation met predefined cutoffs. These analyses again demonstrated the discordance between TF binding and regulation but also revealed a subset of strongly positively regulated genes that tended to be highly bound (Fig. 3D-F). These genes tended to be established TF targets, such as *SSA2* for Hsf1 (Fig. 3D), *OCH1* for Skn7 (Fig. 3E), and *CTT1* for Msn2/Msn4 (Fig. 3F). Overall, however, correlations between the two metrics were generally weak to moderate across TFs and conditions (Fig. 3D-F). The strongest correlation between binding and regulation was observed for Skn7 during oxidative stress (ρ = 0.422), while the weakest was for Msn2/Msn4 under basal conditions (ρ = 0.055).

We also considered the possibility that the discordance between TF binding and regulation was driven by genes with either low or high expression levels. Measurements of lowly expressed transcripts are inherently noisier than those of highly expressed transcripts, while highly expressed genes may be subject to greater redundancy in their regulation by TFs, potentially contributing disproportionately to the category of bound but not regulated genes. Additionally, ChIP has been reported to detect spurious signals near highly expressed genes^24^. Separation of genes by expression level under control conditions, however, did not support a major contribution of these factors to the observed discordance between TF binding and regulation. Across TFs and conditions, expression level was poorly correlated with both RNA fold change and ChIP fold enrichment (Fig. S5). In all expression quartiles, we observed a wide range of fold change and fold enrichment values. Many genes in the lowly expressed quartile showed high ChIP fold enrichment (FE ≥ 5), indicating that ChIP was not preferentially capturing only highly expressed genes. Conversely, many highly expressed genes showed low levels of binding. Additionally, large fold changes in expression (log_2_ FC ≥ 0.5) were observed across expression quartiles, suggesting that the observed changes in expression were not primarily driven by noise associated with low expression (Fig. S5).

### Positively regulated genes are enriched for promoter binding

Our initial focus was on TF-dependent genes that were positively regulated by each TF, but a recent study reported that most yeast TFs exhibit dual activator and repressor functions under basal conditions^15^. To investigate this possibility of dual function under the activating conditions analyzed here, we grouped genes according to whether they were positively (P_adj_ ≤ 0.01, log_2_ fold change ≥ 0.5), negatively (P_adj_ ≤ 0.01, log_2_ fold change ≤ −0.5), or not regulated (P_adj_ ≥ 0.5, −0.25 ≤ log_2_ fold change ≥ 0.25) by each TF under each condition. For the stress conditions, we considered all genes rather than restricting our analyses to those upregulated by stress, as in Fig. S2 and 3. In most experiments, positively regulated targets greatly outnumbered negatively regulated ones, and both groups were outnumbered by non-regulated genes (Fig. 4). Thus, extending findings of a previous report^15^, our results suggest that these TFs exhibit dual functions in activating and repressing genes during both exogenous and endogenous stress, although activation appears to be their predominant role across the basal, stress, and gametogenesis conditions tested.

**Fig. 4.**
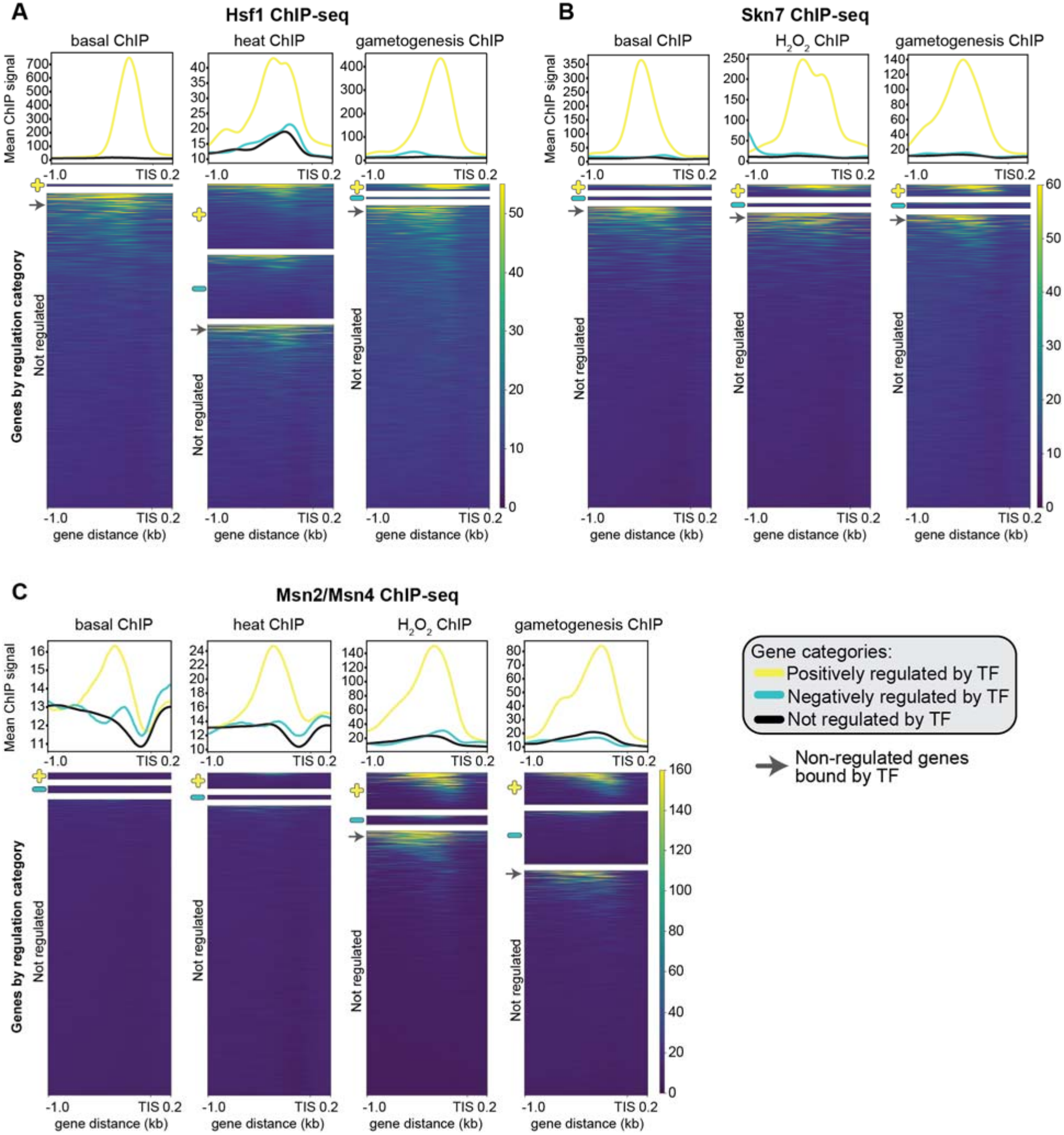
Positively regulated targets enriched for binding while some binding does not affect regulation. **A-C** Metagene plots showing Hsf1 (A), Skn7 (B), and Msn2/Msn4 (C) binding at the promoters of genes that are positively, negatively, or not regulated by each TF under the indicated condition. Columns show TF binding under each condition (basal, stress, gametogenesis). Heatmaps show ChIP-seq signal (CPM normalized, average of two replicates) at individual genes (rows). Genes are grouped by direction of regulation based on differential expression analysis of RNA-seq data under that condition. Positively regulated genes show significantly (P_adj_ ≤ 0.01) higher expression in the control versus depletion (log_2_ fold change ≥ 0.5), negatively regulated genes show significantly (P_adj_ ≤ 0.01) lower expression in the control versus depletion (log_2_ fold change ≤ −0.5), and not regulated genes show not significant (P_adj_ ≥ 0.5) changes in expression in the control versus depletion (−0.25 ≤ log_2_ fold change ≥ 0.25). Within each group, genes are sorted by mean signal. Signal intensity is shown on a color scale (dark to light indicating lower to higher signal), shared across samples. Profiles above each heatmap show the mean ChIP-seq signal across all genes in each group as a function of distance from the translation initiation site (TIS). Each line represents binding at one gene set as indicated in the key. Grey arrows point to genes that show TF binding but are not regulated by that TF under the indicated condition.

We next wondered whether TF binding patterns were similar among positively and negatively regulated targets. To investigate this, we conducted metagene analyses of ChIP signal in the promoters of the positively, negatively, and unregulated genes under all conditions examined. These analyses revealed greater enrichment of TF binding at promoters of positively regulated genes than at those of negatively regulated or non-regulated genes for all TFs and conditions (Fig. 4). However, in most cases, a subset of unregulated genes also exhibited high levels of binding. This is consistent with the large number of bound but not regulated genes noted earlier (Fig. 3).

### Changes in TF binding across conditions often cannot predict differences in regulation

Although our data thus far indicate that in a given condition, most TF binding had no detectable regulatory consequence and many TF-regulated genes did not display TF binding (Fig. 3), we investigated whether changes in TF binding between conditions were predictive of differences in TF-mediated regulation across activation conditions. This would be consistent with a model in which much of TF binding represents “background” binding with no detectable regulatory consequence, while a subset of changes in binding contributes to differential regulation across conditions. To investigate this possibility, we grouped genes according to the condition(s) in which they exhibited significant TF binding (ChIP fold enrichment ≥ 5), then clustered genes within each group based on their RNA fold changes following TF depletion across conditions. Strikingly, with few exceptions, the results of this analysis were inconsistent with a model in which changes in TF binding drive changes in TF target gene regulation across activation conditions, as seen through examples described below (Fig. 5).

**Fig. 5.**
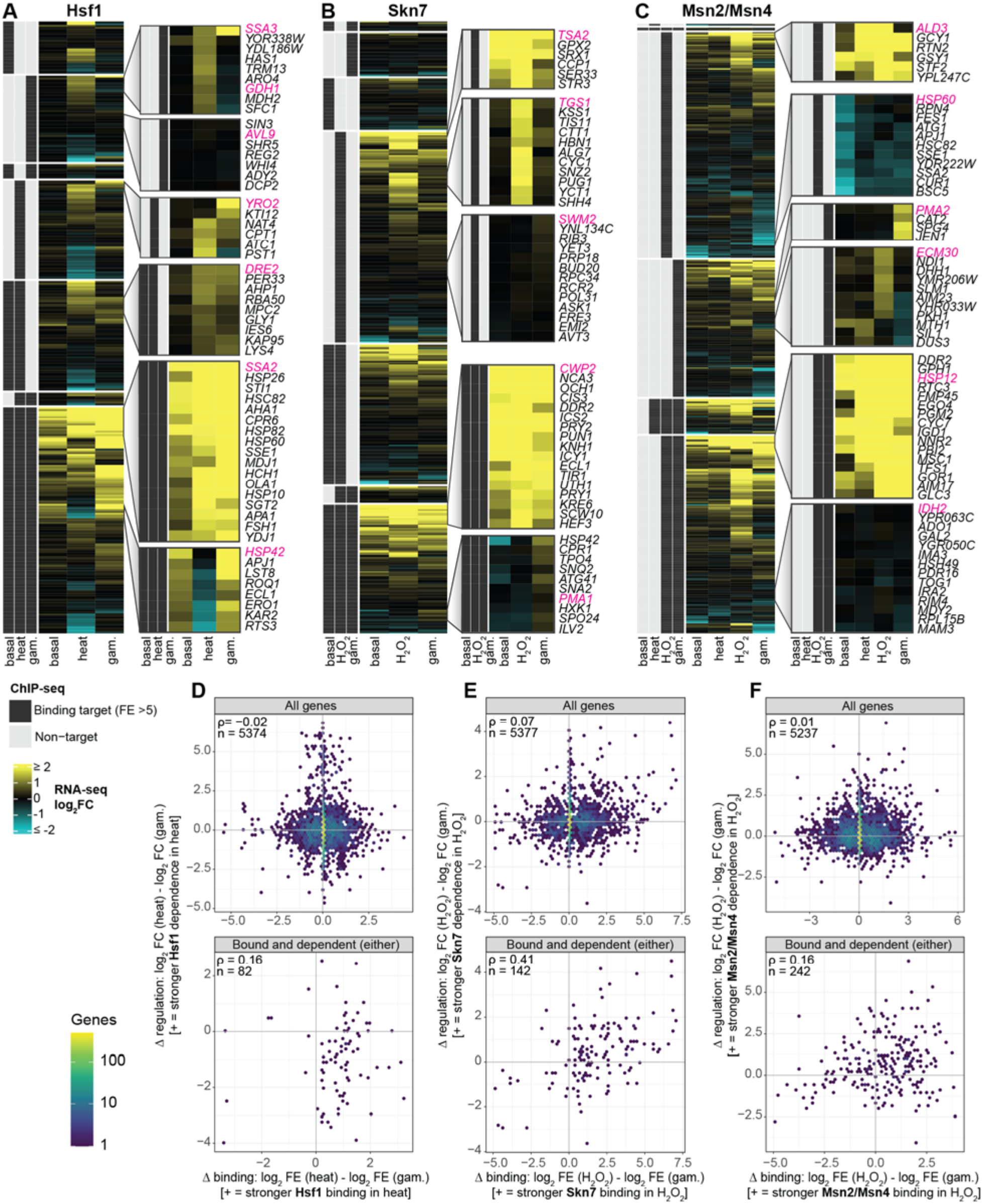
TF binding patterns do not reflect context-specific regulatory patterns. **A-C** Heatmaps showing shrunken log_2_ fold changes (control versus depletion) in transcript abundance for Hsf1-AID (A), Skn7-AID (B), and Msn2/Msn4-AID (C) RNA-seq experiments. Columns represent different conditions (basal, stress, gametogenesis) and rows represent genes. Only genes identified as binding targets in at least one condition are shown. Binding targets were defined as genes whose promoters contained a ChIP peak with fold enrichment (IP over input) ≥ 5 in both replicates. Genes were grouped by binding pattern, and within each group, genes were hierarchically clustered based on their log_2_ fold change values across all conditions using Euclidean distance and complete linkage. See methods for details. Cyan denotes lower and yellow denotes higher expression in the control relative to the corresponding depletion. The left-side annotation shows binding target status in each condition. Several zoomed insets are shown to the right of each heatmap. Genes called out in the main text are colored in magenta. **D-F** Scatter plots showing relationship between changes in TF binding (x-axis) and changes in TF-dependent regulation (y-axis) between stress and gametogenesis (gam.) for Hsf1 (D), Skn7 (E), and Msn2/Msn4 (F). For Msn2/Msn4 the oxidative stress (H_2_O_2_) condition is shown. Binding difference is the log_2_ FE in stress minus log_2_ FE in gametogenesis, where FE is the mean of both replicates and genes with no peak were assigned an FE of 1 before the log transformation. Dependence difference is the DESeq2-calculated log_2_ FC in mRNA upon TF depletion in stress minus that in gametogenesis. Hexagons represent bins of genes and are colored by the number of genes they contain on a log_10_ scale (dark to light indicating fewer to more genes). Positive values on either axis indicate stronger binding or dependence in stress. Upper panel: all genes testable by RNA-seq in both conditions; lower panel: the subset of those genes that are both bound and TF-dependent in at least one condition; n = number of genes. Genes were called bound if ChIP FE ≥ 5 in both replicates, and TF-dependent if P_adj_ ≤ 0.01 and log_2_ FC ≥ 0.5 (DESeq2). Spearman correlation coefficients (ρ) are shown for each panel.

For Hsf1 (Fig. 5A), a small cluster of canonical targets^25,26^, including *SSA2*, exhibited both promoter binding and Hsf1-dependent regulation across all conditions, consistent with the conventional model of simple direct transcriptional regulation. However, other clusters within this “always bound” group exhibited divergent regulatory patterns across conditions. *HSP42*, for example, was bound across all conditions but was positively regulated by Hsf1 only under basal and gametogenesis conditions. Among genes that gained Hsf1 binding specifically during gametogenesis, *SSA3* also exhibited gametogenesis-specific Hsf1-dependent regulation, whereas most others, such as *GDH1* and *AVL9*, did not. Conversely, some genes exhibited regulatory patterns that were distinct from their binding patterns. For example, *YRO2* exhibited significant Hsf1 binding only during heat stress but Hsf1-dependent expression only during gametogenesis. Similarly, among genes that lost Hsf1 binding during gametogenesis, some, such as *DRE2*, remained comparably Hsf1-dependent during gametogenesis and heat stress. Thus, condition-specific patterns of Hsf1 binding had limited predictive value for condition-specific regulation.

Similar conclusions emerged from analysis of Skn7 binding and regulation (Fig. 5B). Established targets such as *CWP2* exhibited both binding and Skn7-dependent regulation across all conditions. Other genes within the “always bound” group, such as *PMA1*, exhibited no detectable Skn7-dependent regulation under any of the conditions examined. Genes bound specifically during oxidative stress also exhibited diverse regulatory patterns. Whereas *TSA2* was Skn7-dependent across all conditions despite significant binding being detected only during oxidative stress, *TGS1* gained both binding and Skn7-dependent regulation specifically during oxidative stress, consistent with the conventional model. In contrast, *SWM2* gained binding during oxidative stress without a corresponding gain in Skn7-dependent regulation. Thus, as with Hsf1, Skn7 binding and regulation coincided for some targets, but binding patterns were generally poor predictors of regulatory patterns.

Msn2/Msn4 binding patterns were similarly poor predictors of regulation (Fig. 5C). Consistent with the nuclear exclusion of these TFs under basal conditions, very few genes were bound across all conditions. Established targets such as *HSP12* were instead found among genes bound during both oxidative stress and gametogenesis. However, other genes with this binding pattern, such as *IDH2*, exhibited no detectable Msn2/Msn4-dependent regulation under any condition examined. Among genes that gained binding specifically during gametogenesis, some, such as *PMA2*, also gained Msn2/Msn4-dependent regulation, as expected under the conventional regulatory model. Others did not, with some, such as *ECM30*, exhibiting stronger Msn2/Msn4-dependent regulation during oxidative stress despite the absence of detectable binding in this condition. Regulatory patterns were similarly diverse among genes bound specifically during oxidative stress: *ALD3* was Msn2/Msn4-dependent during both heat and oxidative stress, whereas *HSP60* was not detectably positively regulated by Msn2/Msn4 under any condition examined.

Overall, these results demonstrate that although TF binding changes substantially across conditions, binding patterns are generally poor predictors of which genes are regulated under a given condition, in contrast to expectations from canonical models of transcriptional regulation. While many well-established TF targets exhibit both binding and regulation across conditions, discordant patterns of binding and regulation are more prevalent.

We considered the possibility that discrete classifications of binding and regulation might obscure quantitative relationships between changes in binding and changes in TF-dependent expression. To address this possibility, we compared changes in TF binding between stress and gametogenesis (Δ log_2_ FE) with corresponding changes in TF-dependent regulation (Δ log_2_ FC) (Fig. 5D-F). For Msn2/Msn4, we selected the stress condition (H_2_O_2_) associated with the largest number of context-specific regulatory targets (Fig. 2E). Across all genes, we observed essentially no correlation between these two measures for any of the TFs (−0.02 ≤ ρ ≤ 0.07). Restricting the analysis to genes that exhibited both binding and TF-dependent regulation in at least one condition revealed only weak correlations for Hsf1 and Msn2/Msn4 (ρ = 0.16 for both) and a moderate correlation for Skn7 (ρ = 0.41). Thus, even when accounting for quantitative changes in binding across conditions, changes in TF occupancy were generally poor predictors of changes in TF-dependent regulation.

### TF-binding patterns at TF-dependent genes lack consistent signatures of context-specific regulation

Our previous analysis (Fig. 5 A-C) grouped genes according to binary classifications of TF binding, as is typically done for studies employing ChIP to investigate TF function, and examined their TF-dependent regulation across basal, stress, and gametogenesis conditions. We next took the reciprocal approach, asking whether genes grouped by their context-specific regulatory behavior exhibited distinguishing patterns of TF-binding. To address this question, we grouped genes according to the condition in which they exhibited TF-dependent expression (Fig. 2E, S2) and performed metagene analyses of promoter-associated ChIP signal for each group across conditions (Fig. 6). Although individual TFs exhibited distinct binding behaviors, we generally observed little correspondence between patterns of TF binding and context-specific regulation (Fig. 6). In other words, the ChIP profiles generally lacked distinguishing features that would allow us to match a given binding condition (column) with its corresponding group of regulatory targets (row).

**Fig. 6.**
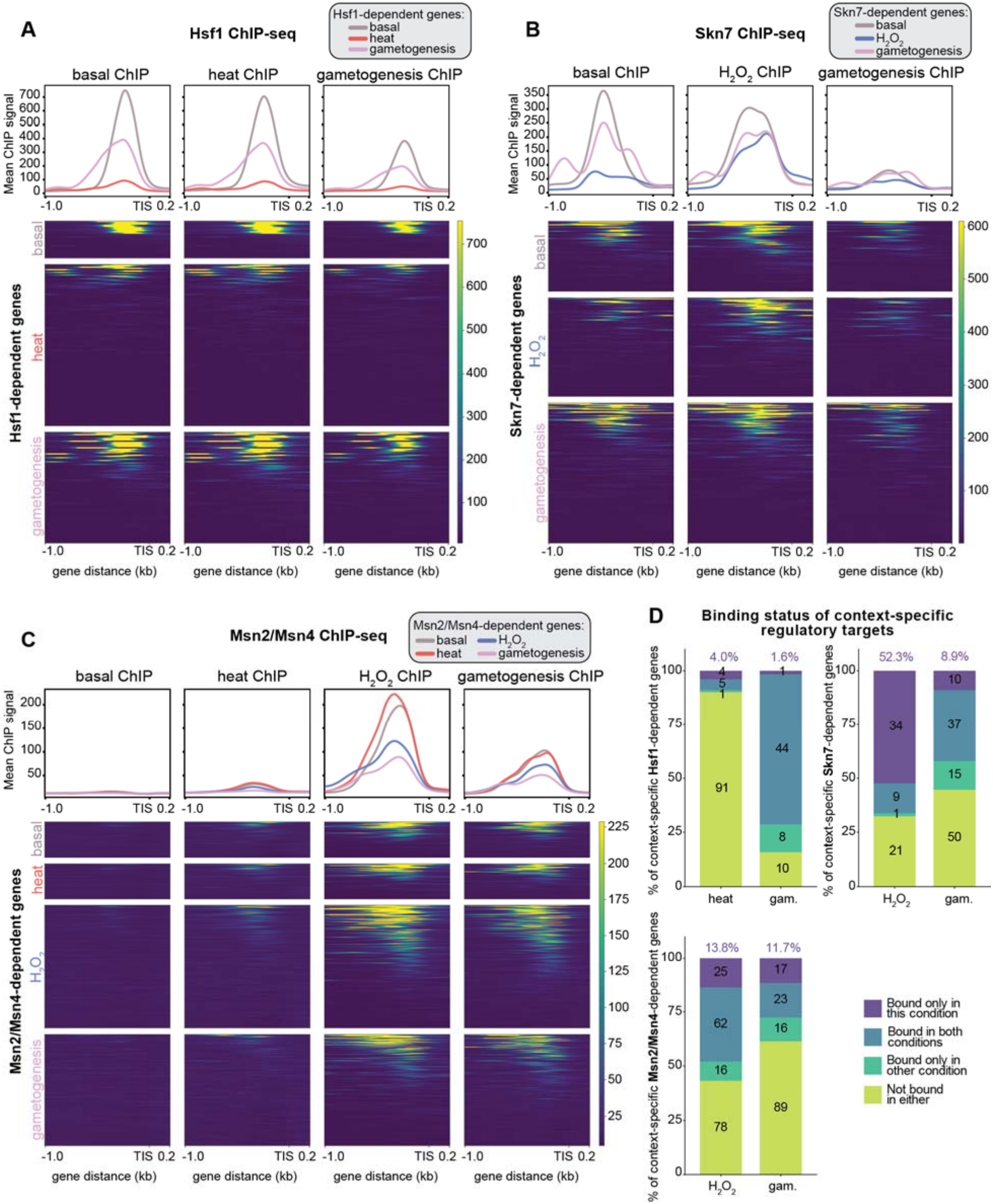
TF binding profiles are similar across many context-specific regulated genes. **A-C** Metagene plots showing Hsf1 (A), Skn7 (B), and Msn2/Msn4 (C) binding at the promoters of TF-dependent genes. Columns show TF binding under each condition (basal, stress, gametogenesis). Heatmaps show ChIP-seq signal (CPM normalized, average of two replicates) at individual genes (rows). Genes are grouped by the condition in which they exhibit TF-dependent expression (based on differential expression analysis of RNA-seq data, defined as in Fig. 2E). Within each group, genes are sorted by mean ChIP signal. Signal intensity is shown on a color scale (dark to light indicating lower to higher signal), shared across samples. Profiles above each heatmap show the mean ChIP-seq signal across all genes in each group as a function of distance from the translation initiation site (TIS). Each line represents binding at one gene set as indicated in the key. **D** Stacked bar plots showing the binding status of TF-dependent genes that are context-specific (stress or gametogenesis), meaning TF-dependent in one condition and not the other. Each gene is classified by whether it is TF-bound in the condition of dependence only, in both conditions, in the other condition, or in neither. Numbers inside segments are gene counts. Numbers above each bar give the percentage of context-specific targets bound only in that condition. Genes were called bound if ChIP FE ≥ 5 in both replicates, and TF-dependent if P_adj_ ≤ 0.01 and log_2_ FC ≥ 0.5 (DESeq2).

Metagene analysis of Hsf1 ChIP signal at the promoters of the three groups of Hsf1-dependent genes revealed remarkably similar binding profiles across conditions. For example, Hsf1 binding profiles at gametogenesis regulatory targets were almost indistinguishable under basal, heat stress, and gametogenesis conditions (Fig. 6A, bottom metagene heatmaps). Thus, despite the existence of gametogenesis-specific Hsf1 regulatory targets (Fig. 2E), binding at these genes did not exhibit a readily distinguishable gametogenesis-specific signature. Similar observations were made for Hsf1 binding at basal and stress regulatory targets (Fig. 6A), suggesting that mechanisms beyond differential TF binding contribute to context-specific Hsf1-dependent regulation.

For Skn7, metagene analysis of promoter binding at basal, oxidative stress, and gametogenesis regulatory targets revealed somewhat different behavior. During oxidative stress, robust Skn7 enrichment was observed at oxidative stress regulatory targets (Fig. 6B, middle metagene heatmaps), consistent with a potential contribution of differential binding to regulation in this condition. This observation is also consistent with the relatively stronger correlation between binding and regulation observed for Skn7 during oxidative stress (ρ = 0.422). However, within the oxidative stress ChIP dataset, similarly robust enrichment was observed at basal and gametogenesis regulatory targets, indicating that strong Skn7 binding was not a distinguishing feature of oxidative stress-specific regulation. Moreover, binding profiles at gametogenesis regulatory targets did not exhibit a distinct gametogenesis-specific signature (Fig. 6B, bottom metagene heatmaps). Thus, while differential Skn7 binding may contribute to context-specific regulation during oxidative stress, additional regulatory mechanisms may contribute to target selection during gametogenesis.

Msn2 and Msn4 exhibited little to no detectable promoter-associated ChIP enrichment across the regulatory target groups under basal and heat stress conditions, whereas enrichment was readily detectable during oxidative stress and gametogenesis (Fig. 6C). This suggested that binding was a major mode of regulation in these latter two activation conditions. Despite many unique Msn2/Msn4-dependent regulatory targets during oxidative stress and gametogenesis, however, binding in these two conditions was similar. Overall, binding appeared lower during gametogenesis, but within each ChIP sample binding at the four groups of genes showed similar levels relative to each other. Gametogenesis regulatory targets exhibited the lowest binding, and basal and heat regulatory targets exhibited the highest binding in both ChIP conditions (Fig. 6C).

These analyses reveal that many TF-dependent genes exhibit detectable binding across multiple activation conditions. However, a central question is whether context-specific changes in binding are predictive of context-specific regulation. In most cases, only a small fraction of context-specific regulatory targets (1.6 – 13.8%) displayed corresponding context-specific shifts in binding (Fig. 6D). Skn7 during exogenous oxidative stress represented a notable exception to the general lack of correspondence, with 52% context-specific regulatory targets exhibiting corresponding context-specific binding (Fig. 6D). Collectively, these analyses reveal distinct binding behaviors among the TFs examined but demonstrate that, with the exception of Skn7 during oxidative stress, ChIP binding patterns generally lack detectable signatures that distinguish context-specific regulatory targets. These findings suggest that differential TF binding alone is insufficient to explain the context specificity of TF-dependent gene expression.

## Discussion

In summary, our investigation of the relationship between TF binding and TF-dependent gene expression revealed a remarkably high degree of context specificity in transcriptional regulation and a surprising lack of predictive value of changes in TF binding for changes in regulation. These findings extend those from a recent study^15^ reporting limited correspondence between TF binding and regulation within individual conditions. Here, by explicitly comparing binding and regulation across conditions, we show that Hsf1, Skn7, and Msn2/Msn4 regulate largely distinct transcriptional programs during endogenous (gametogenesis) and exogenous (stress) activation. Most importantly, changes in TF binding across conditions were generally poor predictors of changes in TF-dependent regulation. These results add to growing evidence^15–17^ that promoter occupancy alone is insufficient to explain TF-dependent gene expression and further suggest that differential binding, on its own, cannot account for the context-specificity of transcriptional regulation.

We previously found that Hsf1, Skn7, and Msn2/Msn4 are active during gametogenesis in the absence of external stress^11^, but the extent to which their gametogenesis regulatory targets overlapped with their basal or stress-induced targets remained unclear. Here, we show that these TFs regulate largely context specific sets of genes. Notably, gametogenesis regulatory targets were not simply a subset of the stress-induced targets, as might be expected if endogenous activation during gametogenesis represented a quantitatively weaker version of exogenous stress activation. Instead, our findings suggest that the developmentally programmed activation of these TFs during gametogenesis produces a qualitatively distinct regulatory output from that observed during exogenous stress. Whether this specificity arises from differences in the mechanisms of TF activation or from differences in the cellular context in which these TFs operate remains to be determined

How do TFs acquire different regulatory targets in different conditions? We asked whether changes in binding could explain this context specificity but found little evidence for a general relationship. Across the TFs and conditions examined, binding and regulation overlapped poorly, with more genes typically exhibiting binding than detectable TF-dependent regulation (Fig. 3). This observation is consistent with recent work showing that, for nearly all yeast TFs, including those studied here, the correspondence between binding and regulation within individual conditions is lower than expected under conventional models of direct transcriptional regulation ^15^. Our findings extend this observation to developmentally programmed TF activation during gametogenesis. There were exceptions, primarily at well-established TF targets, likely because these have historically been strictly defined as genes exhibiting direct regulation and binding. For Hsf1, for example, these included genes such as *HSP82*, *HSC82*, *SSA2*, and *SIS1*^25–27^, which were typically bound and regulated under multiple conditions (Fig. 3A,D). For most genes, however, patterns of binding and regulation were discordant. Even when we explicitly examined changes in binding across conditions, these changes were generally poor predictors of changes in TF-dependent regulation (Fig. 5). Although TF binding changed across conditions, these changes often did not explain changes in regulation (Fig. 5), leaving open the question of how context-specific regulatory targets are determined.

If binding alone is not a good predictor of regulation, what else might contribute? An attractive model involves functional interactions with other TFs or cofactors^4^. Under this model, the large “bound but not regulated” category could include genes that are poised for regulation but require additional factors that are absent or inactive under the conditions tested. The combined action of multiple TFs and cofactors could thus restrict the regulation of particular genes to specific conditions. Alternatively, some genes in this category may be regulated by the TF, but redundant regulation by other TFs could mask the effects of depleting a single factor^16^. Conversely, genes that were regulated without detectable binding may be indirect targets or may be bound at sites or times that our assays did not capture. We note that our binding and expression data capture a finite set of conditions and time points, potentially missing transient interactions or regulatory events that occur outside the conditions or time points examined. Even so, the consistently low overlap between binding and regulation across the basal, stress and gametogenesis conditions suggests that these limitations alone are unlikely to explain the full extent of the observed discordance. Defining the more complex regulatory networks around Hsf1, Skn7, Msn2, Msn4, and other TFs is an important goal for future work. More broadly, our findings suggest that TF binding data alone should be interpreted cautiously as evidence of regulation, and that understanding how a TF directs distinct gene expression programs in different contexts will require looking beyond occupancy of individual TFs at promoters.

## Acknowledgements

We thank Nicholas Ingolia, Michael Rapé, Craig Miller, Jeremy Thorner, Benjamin Styler, Tianyao Xiao, Cyrus Ruediger, and the entire Brar-Ünal lab for comments on this manuscript and for valuable discussions. This work was supported by funds from the John Templeton Foundation (63842), National Institutes of Health (R35GM161985), Pew Charitable Trusts and Astera Institute to EÜ, National Institutes of Health (R35GM134886), Pew Charitable Trusts and Astera Institute to GAB, National Institutes of Health Traineeship (GDTP 5T32GM132022) and National Science Foundation Graduate Research Fellowship (DGE 1752814; DGE 2146752) to A.L.B.

---

**Fig. S1.**
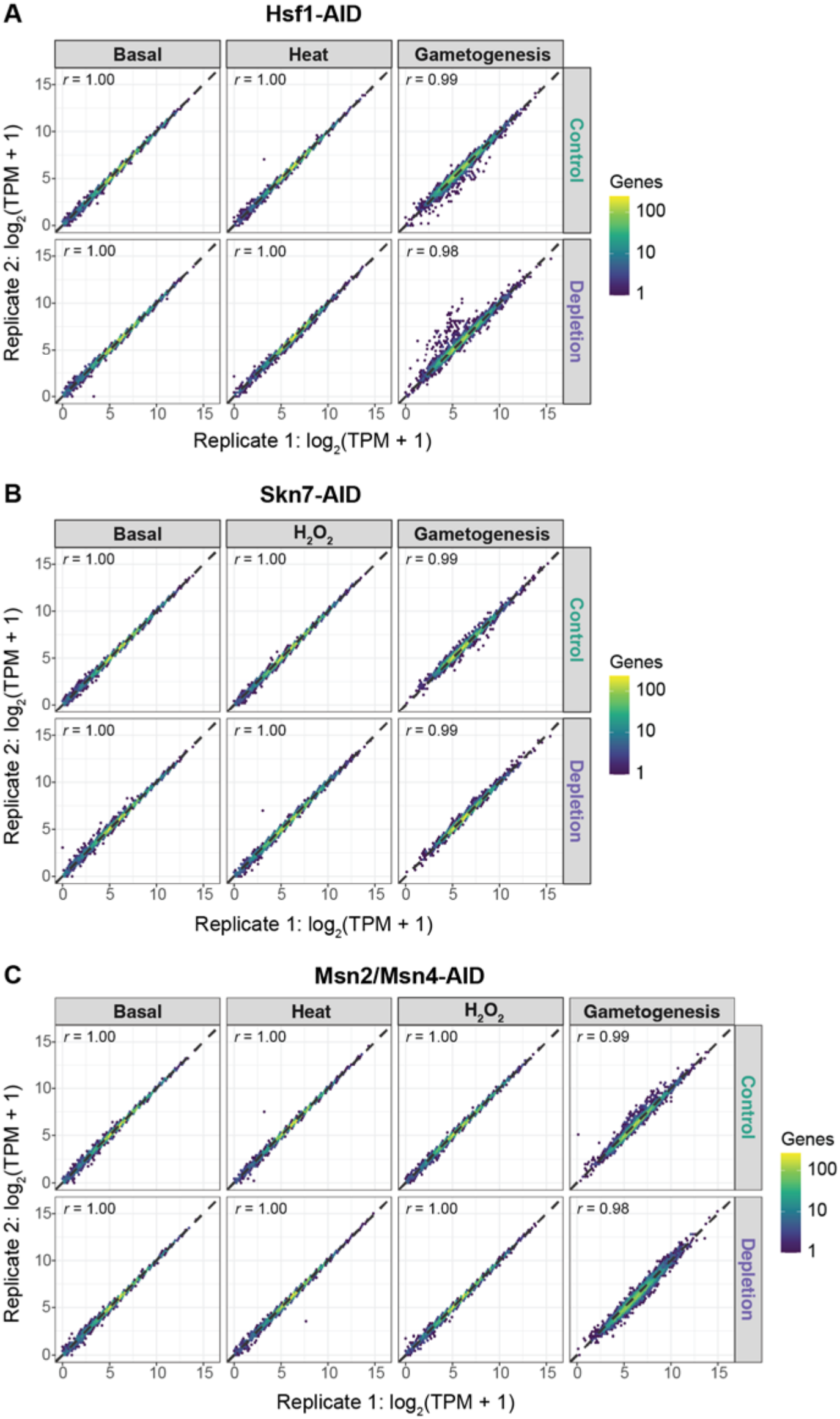
RNA-seq data is highly reproducible. **A-C** Scatter plots comparing log_2_-transformed transcript abundance (TPM +1) for each gene in replicate 1 (x-axis) versus replicate 2 (y-axis) for Hsf1-AID (A), Skn7-AID (B), and Msn2/Msn4-AID (C) experiments. Basal data is from T_0_ timepoint and stress data is from T_30_ timepoint. For gametogenesis^11^, data from the 5 hr (Hsf1-AID), 24 hr (Skn7-AID), and 5.5 hr (Msn2/Msn4-AID) timepoints are plotted. Hexagons represent bins of genes and are colored by the number of genes they contain on a log_10_ scale (dark to light indicating fewer to more genes). The dashed line indicates y = x (perfect agreement). Pearson correlation coefficients (*r*) calculated on log_2_(TPM + 1) values for all genes are shown in the upper left of each panel.

**Fig. S2.**
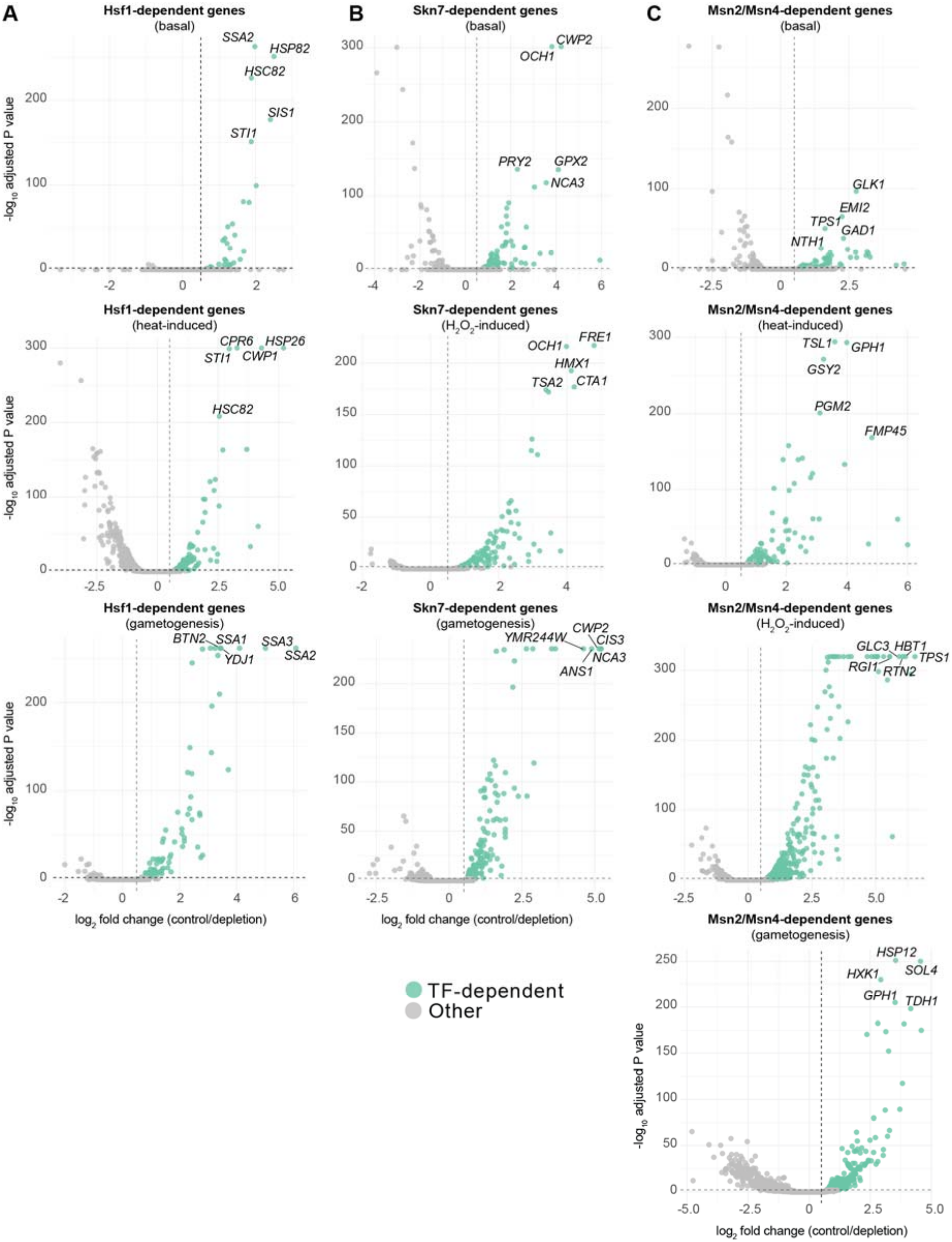
Differential expression analysis reveals TF-dependent genes in multiple contexts. **A-C** Volcano plots showing results from differential expression analyses comparing control and depletion conditions. Samples were collected in duplicate for RNA-seq from Hsf1-AID (A), Skn7-AID (B), and Msn2/Msn4-AID (C) control and depletion strains during basal growth, stress-induction (heat or H_2_O_2_), and gametogenesis. Dashed lines represent log_2_ fold change > 0.5 and P_adj_ < 0.01 cut-offs. Genes that met both criteria were considered TF-dependent and are shown in teal; all others are grey. For stress conditions, TF-dependent genes are limited to those that are upregulated following stress-induction in the control; see methods for details. 5 top genes in each experiment are labeled. Gametogenesis data is from Bishop et al.^11^ Full DESeq2 results can be found in Table S4-6.

**Fig. S3.**
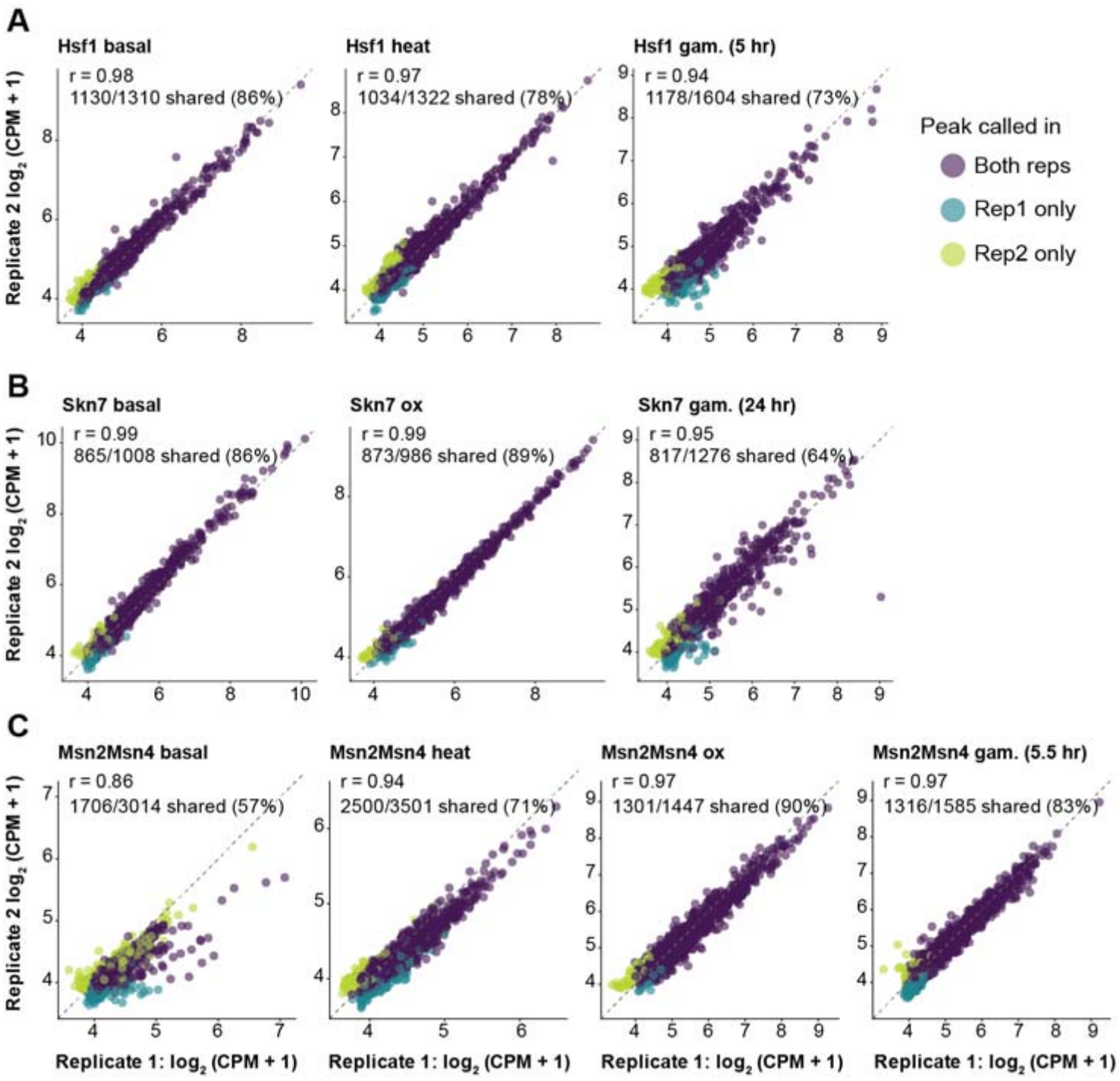
ChIP-seq data is highly reproducible. **A-C** Scatter plots comparing Hsf1 (A), Skn7 (B), and Msn2/Msn4 (C) ChIP-seq signal between replicate 1 (x-axis) and replicate 2 (y-axis) in basal, stress (heat or H_2_O_2_), and gametogenesis (gam.) conditions, matching the RNA-seq conditions in Fig. 1-2. During gametogenesis, ChIP was conducted at a timepoint with high TF-mediated transcriptional activity as determined by RNA-seq (see Bishop et al.^11^). Timepoint (hr in SPO) shown in parentheses; strains were induced to synchronously enter gametogenesis using the P*_CUP1_*-*IME1* system^32^. Each point represents a binding site, defined as the union of peaks called by MACS2 (q < 0.05 with input control) in either replicate; peaks from the two replicates that overlapped were merged into a single site. Full MACS2 results can be found in Table S7-9. Signal is the CPM-normalized read coverage across each site, plotted as log_2_(CPM + 1). Points are colored by whether the site was called as a peak in one or both replicates. The dashed line indicates y = x (perfect agreement). Pearson’s *r* (calculated on the log_2_-transformed values) and the number and percentage of sites shared between replicates are shown in the top left of each panel. During basal conditions, Msn2/Msn4 exhibit low genome-wide binding, leading to noisier results and a lower correlation value.

**Fig. S4.**
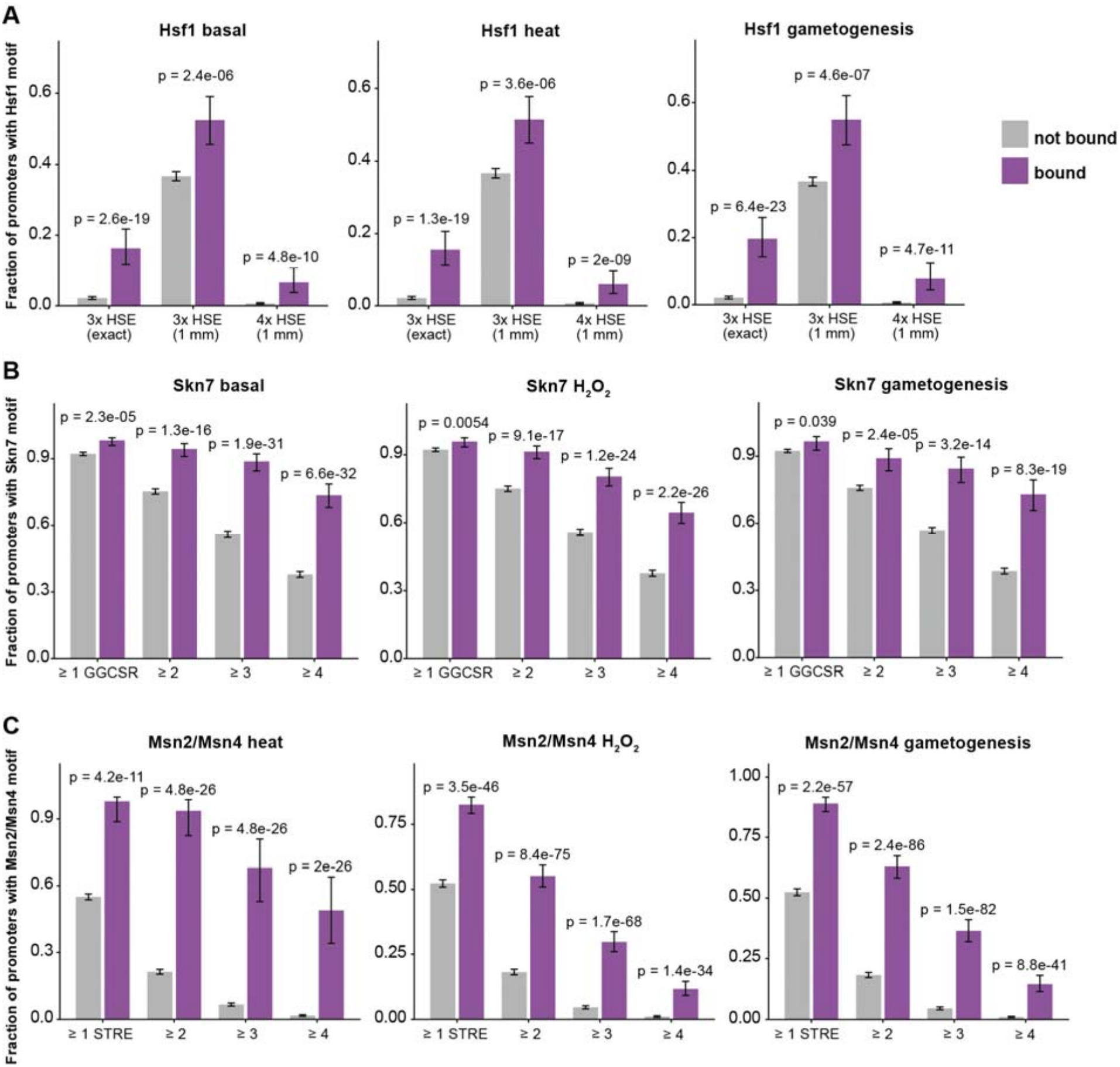
Bound gene promoters are enriched for TF binding motifs. **A** Fraction of Hsf1-bound (ChIP FE ≥ 5) and not bound promoters (1 kb upstream of gene body) containing Hsf1 binding motifs, known as heat shock elements (HSEs). HSEs were defined as alternating inverted repeats of the nGAAn unit^12,17,25,48^, either 3x HSE = GAANNTTCNNGAA or 4x HSE = TTCNNGAANNTTCNNGAA, where N = any base. 3x HSE was scored with either exact matching or allowing 1 mismatch (1 mm). 4x HSE was scored allowing 1 mismatch (1 mm). A promoter was counted if it contained at least one match. Categories are not mutually exclusive. Motifs were counted on both strands. Error bars show exact (Clopper-Pearson) 95% binomial confidence intervals. P values are from two-sided Fisher’s exact tests comparing bound and not-bound promoters, adjusted for multiple testing across motif categories by the Benjamini-Hochberg method. **B** Similar to A, but showing fraction of Skn7-bound and not bound promoters containing Skn7 binding motifs, GGCSR, where S = G or C and R = A or G^49^. Shown is the fraction of promoters containing at least one, two, three, or four GGCSR motifs. Categories are cumulative. **C** Similar to A, but showing fraction of Msn2/Msn4-bound and not bound promoters containing Msn2/Msn4 binding motifs, known as stress response elements (STREs) with sequence AGGGG^49^. Shown is the fraction of promoters containing at least one, two, three, or four STREs. Categories are cumulative.

**Fig. S5.**
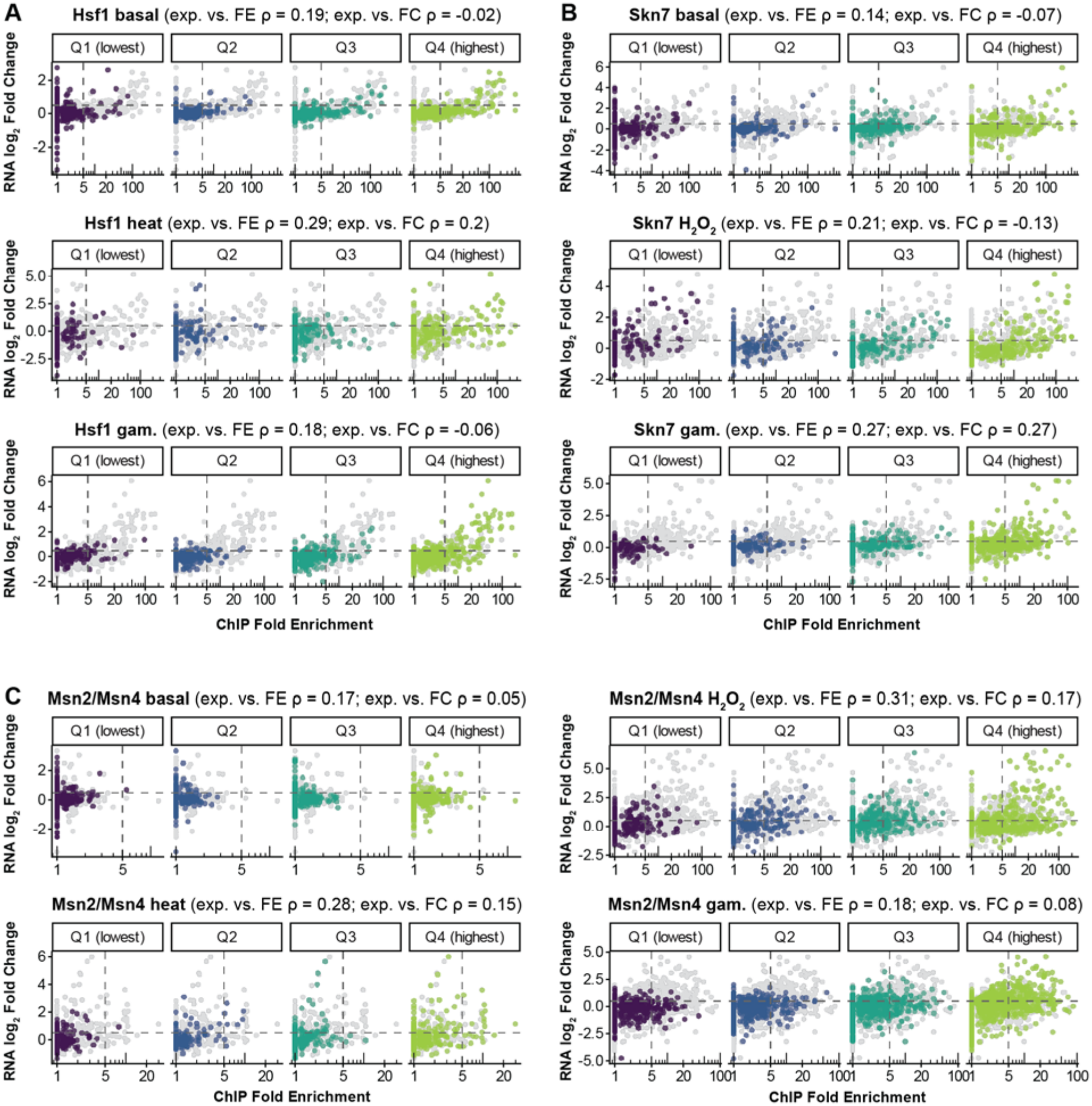
Gene expression level does not explain discordance between RNA fold change and ChIP fold enrichment. **A-C** Scatter plots comparing ChIP-seq fold enrichment (x-axis, log scale) to RNA-seq log_2_ fold change (y-axis) values for Hsf1 (A), Skn7 (B), or Msn2/Msn4 (C) during basal, stress (heat or H_2_O_2_), and gametogenesis experiments. Same as Fig. 3 D-F, but each condition is separated into quartiles (Q1 – Q4) based on gene expression level (TPM), with genes in the labeled quartile colored and all others in grey. Spearman correlation (ρ) values comparing expression (exp.) vs. ChIP fold enrichment (FE) for genes with a peak, and expression vs. RNA log_2_ fold change (FC) for all genes is shown above each set of plots.

## Materials and Methods

### Strain generation

All experiments were performed using *Saccharomyces cerevisiae* strains in the SK1 background. All yeast strains, plasmids, and primers used in this study are listed in Table S1, Table S2, and Table S3, respectively. Gene deletions were generated using standard PCR-based methods^28,29^. Yeast transformation was performed using the lithium acetate method^30^, and proper integration was confirmed by PCR and sequencing. Transformants were backcrossed prior to subsequent use.

The following alleles were generated in previous studies: P*_CUP1_*-OsTIR1^F74G 31^; P*_CUP1_-IME1*^32^; *HSF1*-3V5-IAA17 (*HSF1*-AID), *SKN7*-3V5-IAA17 (*SKN7*-AID), *MSN2*-3V5-IAA17 (*MSN2*-AID), and *MSN4*-3V5-IAA17 (*MSN4*-AID)^11^.

The following alleles were generated in this study: *skn7*Δ, *msn2*Δ, and *msn4*Δ. These deletions were generated by replacing the entire coding sequence of each gene with a NatMX cassette^33^.

### Depletion conditions

For all depletion experiments, we used the AID2 system^18^, which exhibits reduced basal degradation compared to the original AID system^34^. The F74G mutated *OsTIR1* (*Os*; *Oryza sativa*) gene was placed under the control of the copper-inducible P*_CUP1_* promoter. To induce depletion, 50 µM CuSO_4_ (Sigma Aldrich, 209198) and 100 µM of the auxin analog 5-Ph-IAA (MedChemExpress, HY-134653) were added to cultures. All strains were prototrophy matched.

### Growth curves

Cells were grown overnight to saturation in 5 mL YPD (1% yeast extract, 2% peptone, 2% glucose, 22.4 mg/L uracil, and 80 mg/L tryptophan) on a shaker at 30 °C. The following morning, they were diluted to OD_600_ = 0.05 in 200 µL YPD with 50 µM CuSO_4_ and 100 µM 5-Ph-IAA in a 96-well flat bottom plate. For Msn2/Msn4 strains, the overnight growth step was conducted with CuSO_4_ and 5-Ph-IAA for extended TF depletion. A TECAN Spark microplate reader was used to measure OD_600_ every 15 min for 20 hr with shaking in between measurements. For standard conditions, the temperature-controlled chamber was kept at 30 °C; for heat shock conditions, the temperature was kept at 37 °C. For oxidative stress conditions, 2 mM H_2_O_2_ was added to the media at the time of back dilution. Each curve is the average of 3 biological replicates, which are each the average of ≥ 3 technical replicates. OD_600_ values from media only wells were subtracted from all sample well values.

### RNA-seq collections

For all experiments, protein and RNA samples were collected in duplicate from control and depletion strains. Cells were first grown overnight to saturation in YPD on a shaker at 30 °C. The next morning, cultures were back diluted to OD_600_ = 0.2 in YPD and grown until they reached OD_600_ = 0.6. The T_-30_ timepoint (no stress, no depletion) was collected, then 50 µM CuSO_4_ and 100 µM 5-Ph-IAA were added to induce TF depletion. After 30 min, the T_0_ timepoint (basal, TF depletion) was collected. The stress condition was then applied by either moving cultures to a 39 °C shaking water bath to induce heat stress or adding 2 mM H_2_O_2_ to induce oxidative stress. After 30 min of stress, the T_30_ timepoint (stress, TF depletion) was collected, and after an additional 60 min a final T_90_ timepoint was collected. Throughout procedure, flasks with a volume ≥ 10x the culture volume were used to maintain proper aeration.

All gametogenesis RNA-seq data is from Bishop et al.^11^ Briefly, cells were induced to synchronously enter gametogenesis (see sporulation conditions) and samples were collected from ≥ 10 timepoints throughout a meiotic time course.

### Sporulation conditions

Yeast strains were thawed on YPG (1% yeast extract, 2% peptone, 3% glycerol, 2% agar) plates and grown at 30 °C overnight. The next morning, strains were transferred to YPD 4% (1%yeast extract, 2% peptone, 4% glucose, 2% agar) for further outgrowth. Cells were then grown in liquid YPD (1% yeast extract, 2% peptone, 2% glucose, 22.4 mg/L uracil, and 80 mg/L tryptophan) at 30 °C on a shaker for approximately 20 hr, reaching saturation (OD_600_ ≥ 10). Cultures were then back diluted to OD_600_ = 0.25 in BYTA (1% yeast extract, 2% bacto tryptone, 1% potassium acetate, and 50 mM potassium phthalate) and grown at 30 °C on a shaker for another 20 hr, reaching OD_600_ ≥ 5. To induce sporulation, cells were pelleted by centrifugation for 2 minutes at 2,000 rcf at RT, washed with MilliQ H_2_O, and resuspended in SPO (2% potassium acetate with 0.04 g/L adenine, 0.04 g/L uracil, 0.01 g/L histidine, 0.01 g/L leucine and 0.01 g/L tryptophan, adjusted to a pH of 7 with acetic acid) at OD_600_ = 1.9. Cultures were maintained at 30 °C on a shaker for 24 hr. Throughout procedure, flasks with a volume ≥ 10x the culture volume were used to maintain proper aeration. All sporulation experiments used the P*_CUP1_-IME1* synchronization system^32^, causing cells to be arrested prior to meiotic entry due to lack of *IME1* expression, and released into gametogenesis upon addition of 50 µM CuSO_4_ at 2 hr in SPO.

### Immunoblotting

To prepare samples for immunoblotting, trichloroacetic acid (TCA) extraction was performed. 4 OD_600_ units of cells were centrifuged for 2 min at 2,000 rcf at 4°C. Media was aspirated and cells were resuspended in 1 mL of 5% TCA (Fisher Scientific, SA433-500) and incubated at 4°C for ≥ 20 min before being centrifuged for 2 min at 1,000 rcf at RT. Supernatant was aspirated, and cell pellets were washed with 1 mL of acetone. Samples were centrifuged for 5 min at 20,000 rcf at RT and acetone was carefully aspirated. Pellets were dried in a fume hood overnight. The next day, pellets were resuspended in 100 µL protein breakage buffer (50 mM Tris pH 7.5, 1 mM EDTA, 3 mM DTT, 1X Roche cOmplete EDTA-free inhibitor cocktail) and approximately 100 µL acid-treated glass beads (Sigma Aldrich, G8772), then placed in a Mini-Beadbeater-96 (BioSpec) for 5 min to lyse cells. 50 µL of 3X SDS sample buffer (250 mM Tris pH 6.8, 8% β-mercaptoethanol, 40% glycerol, 12% SDS, 0.00067% bromophenol blue) was then added to each sample. Samples were then denatured at 95°C for 5 min and centrifuged for 5 min at 20,000 rcf at RT before electrophoresis.

For immunoblotting, 6 µL of each sample was loaded onto a 4–12% Bis-Tris Bolt gel (Thermo Fisher) and run at 150V for 55 min in 1X Bolt MES SDS running buffer (Thermo Fisher, B000202) alongside Precision Plus Protein Dual Color Standards (BioRad, 1610394) to determine protein size. Proteins were then transferred to a 0.45 µm nitrocellulose membrane using a Trans-Blot Turbo System (Bio-Rad) using the 30-minute standard protocol. Membranes were blocked in PBS Intercept Blocking Buffer (LI-COR Biosciences, 927-70001) for 1 hour, then incubated in primary antibody diluted in PBS Intercept Blocking Buffer overnight. The following primary antibodies were used: 1:2,000 mouse anti-V5 (Invitrogen, R960-25, RRID:AB_2556564); 1:20,000 rabbit anti-hexokinase (Rockland, 100-4159, RRID:AB_219918). Membranes were washed 3 times in PBS-T (PBS with 0.1% Tween-20) and incubated in secondary antibody diluted in PBS Intercept Blocking Buffer for 2 hours at RT. The following secondary antibodies were used: 1:15,000 goat anti-mouse conjugated to IRDye 800CW (LI-COR Biosciences, 926–32212, RRID:AB_621847) and 1:15,000 goat anti-rabbit conjugated to IRDye 680RD (LI-COR Biosciences, 926–68071, RRID:AB_10956166). Blots were then washed 3 times in PBS-T and imaged on an Odyssey CLx system (LI-COR Biosciences). Image analysis and quantification was performed using ImageStudio (LI-COR Biosciences, version 5.5.4).

### RNA extraction

For all RNA extractions, cells were first collected by centrifugation for 2 min at 2,000 rcf at 4 °C. Media was then aspirated, and cell pellets were flash frozen in liquid N_2_. Cell pellets were then thawed on ice and resuspended in 400 µL TES buffer (10mM Tris pH 7.5, 10mM EDTA, 0.5% SDS). 400 µL acid-phenol (Sigma Aldrich, P4682) and approximately 200 µL of acid-treated glass beads (Sigma Aldrich, G8772) were then added to each cell suspension. Samples were placed in a thermomixer at 65°C and 1400 rpm for 30 min. Samples were then centrifuged for 5 min at 20,000 rcf at 4 °C, and the top aqueous layer was transferred to a new microcentrifuge tube containing 350 µL chloroform. Samples were then centrifuged again for 5 min at 20,000 rcf at RT, and the top aqueous layer was transferred to a low-adhesion microcentrifuge tube containing 400 µL isopropanol and 55 µL NaOAc pH 5.5. Tubes were inverted several times and incubated overnight at −20°C. The next day, RNA was pelleted by centrifuging samples for 20 min at 20,000 rcf at 4°C. RNA pellets were washed with 1 mL 80% EtOH and centrifuged again for 10 min at 20,000 rcf at 4 °C. EtOH was aspirated and dried RNA pellets were resuspended in DEPC H_2_O. Total RNA concentrations were quantified by Qubit 3 Fluorometer (Invitrogen).

### RNA-seq library preparation and sequencing

Following total RNA extraction, mRNA was selected using NEXTFLEX Poly(A) Beads 2.0 (Revvity, NOVA-512993) following the manufacturer’s instructions. 5 µg of total RNA was used as input for all libraries. Sequencing libraries were generated using the NEXTFLEX Rapid Directional RNA-Seq Kit 2.0 (Revvity, NOVA-5198-03), following manufacturer’s instructions. NEXTFLEX Unique Dual Index Barcodes (Revvity, NOVA-514151) were used during the adapter ligation step. Final library concentrations were quantified by Qubit 3 Fluorometer (Invitrogen), and library size was assessed using an Agilent 4200 TapeStation. Samples were submitted for 150 bp paired-end sequencing on a NovaSeqX at QB3 Genomics, UC Berkeley, Berkeley, CA, RRID:SCR_022170.

### RNA-seq data analysis

Reads were aligned to the SK1 genome using HISAT2^35^ and sorted and indexed using SAMtools^36^. Transcript per million (TPM) quantifications were generated using StringTie^37^, and raw counts were generated using featureCounts^38^ for differential expression analysis. To assess reproducibility between replicates, concordance was quantified with the Pearson correlation coefficient (*r*) of the log_2_(TPM+1) values, calculated across all genes. Scatter plots were generated in R (version 4.5.1) with ggplot2^39^ (version 4.0.3).

Differential expression analyses comparing control and depletion conditions (Fig. S2) were conducted using DESeq2 (version 1.48.2)^40^. For basal experiments, raw gene counts from the T_0_ timepoint were used, and replicate and condition were set as factors, with the depletion (+*OsTIR1^F74G^*) condition set as the reference so genes more highly expressed in the control (−*OsTIR1^F74G^*) could be identified. The default Wald test and Benjamini-Hochberg p-value adjustment methods were used and a significance cut-off of P_adj_ ≤ 0.01 and a log_2_ fold change ≥ 0.5 cut-off were set. Any genes with fewer than 100 counts across samples were filtered out of the analysis. For the stress experiments, data from the T_30_ timepoint was used, and the DESeq2 analyses were conducted the same as above. To define genes as having TF-dependent regulation under stress (Fig. 2E,3,6), they were further filtered for genes whose expression increases with stress in the control. Using DESeq2, these stress-induced genes were defined as genes whose expression is significantly (P_adj_ ≤ 0.01) higher at T_30_ compared to T_-30_ (log_2_ fold change ≥ 0) in the control strain. For gametogenesis experiments, the analyses are replicated from Bishop et al.^11^ Briefly, 3-4 relevant meiotic timepoints were first selected for the analysis based on when TF activity peaked. Differentially expressed genes were then identified using DESeq2 with time, replicate, and condition as factors and the same cut-offs as above. Differential expression analyses were visualized using ggplot2.

To generate heatmaps (Fig. 2), per-replicate log2 fold changes were calculated from DESeq2 median-of-ratios normalized counts. For each gene, the normalized count in each control (−*Os*TIR1^F74G^) replicate was divided by the normalized count in each depletion (+*Os*TIR1^F74G^) replicate of the same condition. After adding a pseudocount of 1, the ratio was log_2_-transformed. For the gametogenesis datasets, one timepoint based on timing of TF activity^11^ was used: 5 hr for Hsf1, 24 hr for Skn7, and 5.5 hr for Msn2/Msn4. Log_2_ fold change values from each condition were combined into a single matrix and the heatmaps were generated using ComplexHeatmap^41^ (version 2.24.1). Genes (rows) were hierarchically clustered using Euclidean distance and Ward’s D2 linkage.

The analyses in Fig. 5 were restricted to genes identified as binding targets in at least one condition (basal, stress, or gametogenesis). Binding targets were defined as genes whose promoters contained a ChIP peak with fold enrichment (IP over input) ≥ 5 in both replicates (see ChIP-seq data analysis). Each gene was assigned a binding pattern based on which conditions it was a binding target. Genes were grouped by pattern, and within each group genes (rows) were hierarchically clustered based on their log_2_ fold change values across all conditions using Euclidean distance and complete linkage. These DESeq2-calculated log_2_ fold changes were based on both replicates and were shrunken using the apeglm estimator^42^ via lfcShrink. The left-side annotation shows binding target status in each condition. Heatmaps were generated using ComplexHeatmap.

### Chromatin immunoprecipitation (ChIP)

For all ChIP experiments, two replicates were collected using strains that express 3V5-tagged TFs. For the basal and stress ChIP collections, saturated overnight YPD cultures were back diluted to OD_600_ = 0.2 and grown on a shaker at 30 °C to OD_600_ = 0.8. The cultures were then split into two flasks – one maintained at basal conditions and one with either heat (39 °C water bath) or oxidative stress (2 mM H_2_O_2_) applied. After 30 min, 120 OD_600_ units of cells were harvested for ChIP. Cells were fixed using fresh 1% formaldehyde (252549; Sigma-Aldrich) with periodic inversion at room temperature for 15 min. The cross-linking reactions were quenched using 125 mM glycine (BP381-1; Thermo Fisher Scientific) with light shaking for 5 min. Cells were pelleted at 4 °C, then washed using ice-cold PBS and pelleted again. The supernatant was discarded, and cell pellets were resuspended in cold FA lysis buffer (50 mM Hepes, pH 7.5 [BP310-1; Thermo Fisher Scientific], 150 mM NaCl, 1 mM EDTA, 1% Triton [T9284; SigmaAldrich], 0.1% sodium deoxycholate [D6750; Sigma-Aldrich]) with 0.1% SDS and protease inhibitors (Roche cOmplete protease inhibitor cocktail, PMSF, Pepstatin A). SDS was added fresh to every buffer from a 20% stock solution. Samples were centrifuged, the supernatant was discarded, and pellets were flash frozen in liquid nitrogen. For the gametogenesis ChIP collections, SPO cultures were set up as described above. Approximately 300 OD_600_ units of cells were harvested at 5 hr for Hsf1, 24 hr for Skn7, and 5.5 hr for Msn2/Msn4. Cells were treated as above.

Cell pellets were thawed on ice, approximately 500 μL zirconia beads (11079105z; BioSpec) were added, and cells were resuspended in cold FA lysis buffer with 0.1% SDS and protease inhibitors. Cells were lysed by beadbeater (Mini-Beadbeater-96, BioSpec Products) and lysates were collected by centrifuging at 500 rcf for 1 min. All centrifugation steps were carried out at 4 °C. Cell debris was pelleted at 2,000 rcf for 3 min. Supernatants were retrieved and centrifuged at 20,000 rcf for 15 min to pellet chromatin. Chromatin pellets were resuspended in cold FA lysis buffer with 0.1% SDS and protease inhibitors and moved to 15-ml sonication tubes containing 300 μL sonication beads (C01020031; Diagenode). Samples were sonicated in a Bioruptor Pico (Diagenode) for 30-s on/30-s off for 8 cycles to generate DNA fragments ranging from 150–400 bp. Samples were centrifuged at 20,000 rcf for 1 min, and the supernatant was saved. For the IP, 40 μL mouse anti-V5 agarose slurry (A7345; MilliporeSigma) was washed three times using cold FA lysis buffer with 0.1% SDS. For each wash, agarose beads were nutated for 5 min at 4 °C, then pelleted by centrifugation at 1,000 rcf for 30 seconds. 30 μL of sheared chromatin was set aside prior to the IP as input. The remaining chromatin was added to the washed anti-3V5 beads and nutated overnight at 4°C. The next day, beads were washed twice with FA lysis buffer with 0.1% SDS, twice with a high-salt buffer (FA lysis buffer with 0.1% SDS, and 250 mM NaCl), and twice with a high detergent buffer (10 mM Tris, pH 8, 250 mM LiCl, 0.5% NP-40 [56741; MilliporeSigma], 0.5% sodium deoxycholate, and 1 mM EDTA). 130 μL of TE (10 mM Tris, pH 8, 1 mM EDTA) with 1% SDS was added to both the IPs and inputs. Samples were eluted by shaking in a ThermoMixer (Eppendorf) at 450 RPM and 65°C overnight. Samples were cleaned up using QIAquick PCR Purification Kit (28104; Qiagen).

### ChIP-seq library preparation and sequencing

Sequencing libraries were generated using the NEXTFLEX Rapid DNA-Seq kit 2.0 (NOVA 5188-02; Revvity) according to the manufacturer’s instructions. SPRIselect beads (B23318; Beckman Coulter) were used to select for fragments between 200 and 700 bp. Final library concentrations were quantified by Qubit 3 Fluorometer (Invitrogen), and library size was assessed using an Agilent 4200 TapeStation (Agilent Technologies, Inc.). Samples were submitted for 150 bp paired-end sequencing on a NovaSeqX at QB3 Genomics, UC Berkeley, Berkeley, CA, RRID:SCR_022170.

### ChIP-seq data analysis

Reads from input and IP samples were aligned to the SK1 genome using Bowtie2^43^ (version 2.3.4.1) and sorted and indexed using SAMtools. Peaks were called with MACS2^44,45^ (version 2.2.9.1) in paired-end mode (−f BAMPE) on the ChIP BAM files using the corresponding input BAM as the control. Duplicate reads were handled with −-keep-dup auto. Default significance thresholds were used (q < 0.05). To assign binding to genes, promoters were defined as the region 1 kb upstream of each gene, then using GenomicRanges^46^ (version 1.60.0), a peak was assigned to a gene when its summit overlapped with that gene’s promoter. Only genes with peaks meeting a fold enrichment (IP over input) ≥ 5 cutoff in both replicates were defined as binding targets for analyses in Fig. 3 and 5.

Genome coverage tracks (bigWig) were generated from the aligned BAM files using bamCoverage from deepTools^47^ (version 3.5.6). Coverage was calculated in 10 bp bins and normalized to counts per million mapped reads (CPM). Using paired-end data, reads were extended to the full fragment size (−-extendReads), and coverage was centered on the fragment midpoint (−-centerReads). Replicate concordance was assessed by taking the union of MACS2 peaks called in each replicate, quantifying the mean CPM-normalized bigWig signal across each merged peak, and calculating Pearson’s correlation on log_2_(CPM + 1) values. For metagene analyses, replicates were averaged using bigwigCompare from deepTools. Metagene plots (Fig. 4,6,7) were generated using computeMatrix reference point and plotHeatmap. Bed files containing either condition-specific (Fig. 6,7) or differentially regulated (Fig. 4) sets of genes as defined by DESeq2 analyses (Fig. S2) were input as the regions to plot.

